# Effects of a Simulated Scotoma on Gaze Behavior during the Exploration of a Virtual City

**DOI:** 10.64898/2026.12.07.771839

**Authors:** Safa Andac, Jasmin L. Walter, Khaldoon O. Al-Nosairy, David L. Mann, Peter König, Michael B. Hoffmann

## Abstract

Visual field disorders such as glaucoma and age-related macular degeneration affect daily life navigation. Standard perimetry maps the defect, but reveal little about how vision is used during exploration. Examining gaze behavior during navigation in a naturalistic virtual reality (VR) environment promises to fill this gap. We investigated the impact of simulated scotoma on gaze behavior for a 30-minute exploration of a virtual city. Twenty-four healthy participants were grouped into three conditions (n=8 each), control, central (5° mask), and peripheral scotoma (5° aperture). Buildings served as regions of interest to extract two measures from the eye-tracking data, i.e. dwell time, a local measure of how long gaze stayed on a building, and node degree centrality (NDC), a global measure of how strongly a building served as a landmark in the city. Mean dwell time increased only for peripheral scotoma simulation compared to controls (p < .01), no effect on mean NDC was evident. These findings suggest that simulated peripheral scotoma has a short-term effect on local gaze behavior, but leaves global gaze behavior unaffected. This demonstration provides proof-of-concept that VR-based gaze analysis can aid the detection of functional consequences of visual field restrictions on daily life navigation in respective patients.

## Introduction

During exploration the gaze is not distributed randomly but is guided by visual salience, task goals, and the layout of the environment(Hayhoe & Ballard, 2005). As a consequence, eye movements bear potential as a direct behavioral measure of how visual impairment affects spatial exploration and navigation. For patients with visual field loss, eye movement data might be particularly informative as standard clinical tests, e.g., visual field testing with perimetry, reveal little about how patients use their remaining vision during everyday activities(Richman et al., 2010). In this regard, previous studies have demonstrated that patients with peripheral or central visual field defects, e.g. in glaucoma and age-related macular degeneration (AMD), respectively, develop compensatory gaze strategies that are task-specific and individually variable(Gameiro et al., 2018; Nieboer et al., 2025; Smith et al., 2012; Wiecek et al., 2012).

Glaucoma and AMD are two major causes of visual field loss. Glaucoma is typically characterized by progressive peripheral visual field loss and is associated with reduced mobility, increased fall risk, and impaired hazard detection during locomotion(Friedman et al., 2007; Ramulu et al., 2019; Turano et al., 1999). AMD, by contrast, is characterized by retinal damage in the central vision field, disrupting the high-acuity information needed for reading and face recognition(Cheong et al., 2008; Crossland et al., 2005; Verghese et al., 2021). Both conditions have a strong impact on the quality of life of the affected individuals(Azoulay-Sebban et al., 2020; Gazanchian & Jansonius, 2024). Their distinct patterns of field loss suggest that each affects exploratory behavior via different behavioral mechanisms, as peripheral loss degrades surrounding spatial information whereas central loss disrupts directly fixated information. Due to intersubject variability in disease duration, severity, and effects of long-term adaptation, patient studies alone cannot easily isolate the immediate relevance of the visual field defect itself to gaze behavior and mobility. Prior to dedicated patient-investigations, short-term effects should be demonstrated as proof-of-concept of a testing paradigm under controlled yet naturalistic conditions. Investigations in a virtual reality environment for simulated visual field defects in healthy controls appear of promise for this purpose.

Virtual reality (VR) offers a new avenue for the experimental investigation on the impact of visual field loss on gaze behavior under controlled yet naturalistic conditions. By rendering a gaze-contingent simulated scotoma, this approach can model peripheral or central field loss, as in glaucoma and AMD, respectively, while keeping other participant characteristics constant(Jones et al., 2020; McIlreavy et al., 2012; Walsh & Liu, 2014).

The clinical relevance of such an approach is indicated by recent VR studies demonstrating that simulated field loss can impair visual search and navigation-related behavior in three-dimensional environments, with distinct consequences for central and peripheral loss(E. David et al., 2020; E. J. David et al., 2021; Veerkamp et al., 2025, 2026). These studies demonstrate the large potential of VR for a better understanding of the behavioral consequences of visual field loss, but they largely examine behavior in rather confined spaces where the spatial mapping is rather straight forward to learn (e.g., within a house or supermarket). In this regard, it remains unclear how simulated visual field loss affects gaze behavior during the exploration of more complex environments where the spatial mapping is much more complex and therefore vision loss could have a rather profound effect.

Navigation through a naturalistic virtual city brings complex demands on the visual system, as it requires participants to sample individual visual targets while also using gaze to develop a spatial map of the environment in which they are navigating. In this regard, previous work(Walter et al., 2022, 2025) developed a comparable VR-city paradigm to show that exploratory gaze can be represented as a gaze graph, in which buildings serve as nodes and gaze transitions between buildings as edges. In this framework, node degree centrality (NDC) describes how strongly a building is connected within the gaze graph, and highly connected buildings function as landmarks for navigation and spatial mapping. Building on this approach, the present study extended previous VR work by combining gaze-contingent scotoma simulations with gaze-graph measures during exploration. Hence, instead of focusing only on isolated eye movements, we assess gaze at two complementary levels: (1) how visual attention is allocated to individual landmarks (buildings), and (2) how gaze exploration is organized for mapping across the environment as a whole.

The aim of this study was to examine the degree to which simulated visual field loss impacts gaze behavior when moving through a complex virtual environment. Specifically, we tested whether simulated central and peripheral scotomas affected two measures of exploratory gaze behavior compared with normal viewing: (1) Dwell time on individual buildings as a local measure of gaze behavior, and (2) NDC as a global measure of gaze behavior. Because peripheral scotomas leave fixated buildings visible but reduces the surrounding spatial information, we expected prolonged fixations on individual buildings (i.e, increased dwell times). By contrast, central scotomas were expected to result in shorter fixations (dwell times) due to masking of the high-acuity information. For NDC, we hypothesized that both central and peripheral scotomas would decrease the NDC.

## Results

To examine how simulated scotomas affect gaze behavior during exploration, we applied a stationary VR paradigm. Participants were seated and explored a virtual city as “tourists” in a free-viewing task for 30 minutes while their eye movements were tracked. This allowed us to observe their natural gaze behavior in the absence of a specific search task. We applied three viewing conditions with different levels of visual field restrictions as depicted in Figure 1A: a (1) ‘Control’ condition which served as a reference condition with unrestricted display visibility, and two gaze-contingent scotoma-simulation conditions, in which the blurred region moved in real time with the participant’s gaze. Specifically: (2) a ‘Central Scotoma’ condition, where the central 5° radius was blurred; and (3) a ‘Peripheral Scotoma’ condition where the display outside the central 5° radius was blurred. 24 participants were randomly assigned to one of the viewing conditions (factor ‘CONDITION’).

**Figure 1.**
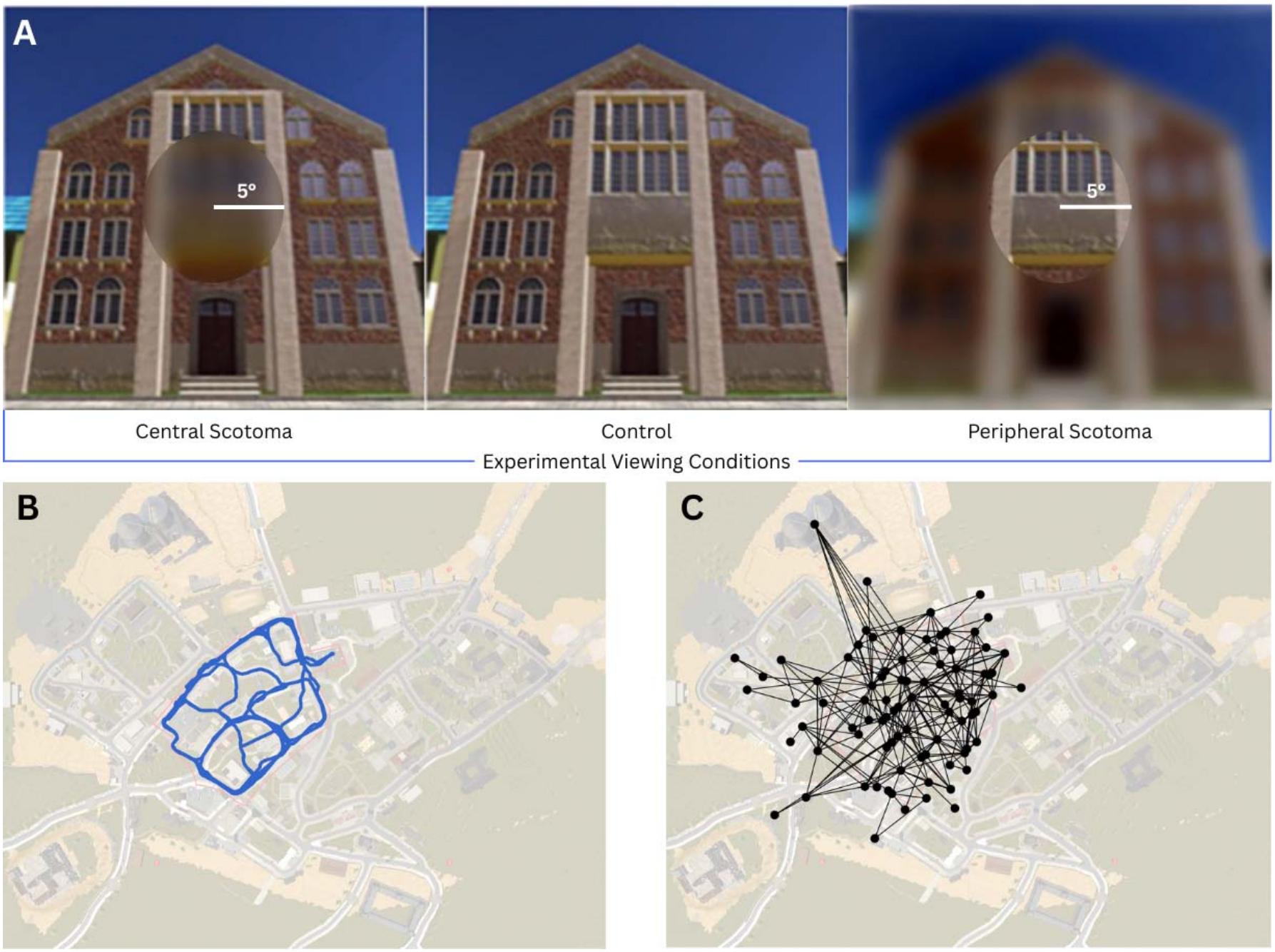
Viewing conditions, exploration, and gaze-graph construction. **(A)** Representation of the gaze-contingent scotoma simulations, depicting a 5° central scotoma simulation (left), control condition (center), and a peripheral scotoma simulation (right) that is outside the central region of 5°. **(B)** A 30-minute exploration trajectory of a control participant within the “inside” region of Westbrook; the soft-thin-red line indicates the restriction boundary defining the inside area of the city where the journey was contained. **(C)** The resulting gaze graph was derived from the exploration phase, where nodes represent individual viewed buildings and edges represent gaze transitions between them. This gaze graph serves as the basis for analyzing local behavior via dwell time and global behavior through NDC across CONDITION.

To characterize gaze behavior meaningfully in the virtual city, buildings served as the central unit of our analysis. So, we defined each building in the city as it’s own region of interest (ROI), enabling us to associate each gaze event with the corresponding building. However, not all buildings were equally accessible. Because the city was too large to be fully explored in 30 minutes, we restricted the accessible area to a central “inside” region by introducing road blockages, while the “outside” region remained visible but inaccessible (Figure 1B). Hence, we distinguished between these two areas in our analysis by employing the factor ’REGION’ (inside vs. outside). Together, building identity and spatial location provided a structured characterization of gaze behavior, forming the basis for the analyses.

For a quantitative analysis of exploration behavior, we modeled the gaze data following a previously established procedure(Walter et al., 2022). A gaze graph reflects how a participant explored a city, i.e., which buildings drew their attention and how their gaze moved between them over the course of an exploration session. Formally, buildings (ROIs) that were gazed towards are represented as nodes, and gaze shifts between buildings (ROI-to-ROI transitions) are represented as edges, irrespective of the direction of the gaze shift. The method yields an example of a gaze graph shown in Figure 1C.

From a gaze graph, we derived two complementary outcome measures. First, dwell time captured the average duration of each dwell, that is, each single, uninterrupted gaze episode directed towards a building, beginning when gaze first intercepted the building (ROI) and ending when gaze shifted away. Dwell time thus captures the duration of each such episode and serves as a measure of local behavior. Second, the node degree centrality (NDC) reflects the number of distinct buildings that were viewed immediately before or after a given building over the course of the exploration session. A value of 5, for instance, indicates that direct gaze transitions occurred between a given building and five other different buildings, with higher values marking more important hubs in the gaze-graph. NDC, therefore, captures each building’s connectivity within the gaze graph and serves as a measure of global gaze behavior.

To analyze both outcome measures, we applied generalized linear mixed models (GLMMs). This statistical framework extends conventional linear regression by accounting for the hierarchical structure of the data, where multiple observations are nested within both buildings and participants. Specifically, buildings naturally differ in visual prominence and size, and participants naturally differ in exploration behavior, both of which can influence gaze behavior independently of CONDITION. Rather than averaging across these differences, GLMMs model them explicitly, allowing the effects of REGION and CONDITION to be estimated while accounting for these natural sources of variability. The significance of each factor was then evaluated by testing whether adding it significantly improved model fit, using the likelihood ratio test (LRT). This test is analogous to testing whether adding a predictor significantly improves explained variance in standard linear regression.

The results are presented separately for each outcome measure. We report the model comparisons to establish the effects of REGION and CONDITION. Since REGION reflects the structural layout of the virtual city rather than the manipulation of interest, it was entered first into the analysis to control for its effect, followed by CONDITION, which was the factor of primary interest for gaze behavior. Following these model comparisons, we examined the variance structure of the gaze data to support the interpretation of the results, using two complementary metrics analogous to the measure of eta squared when evaluating the effect size in ANOVA testing. First, intraclass correlation coefficients (ICCs) quantify how much of the total variance in gaze behavior is attributable to differences between buildings and between participants.

Second, marginal and conditional R² values(Nakagawa et al., 2017) capture the contribution of the fixed effects (REGION and CONDITION) to the variance in gaze behavior. Marginal R² reflects variance explained by the fixed effects alone, while conditional R² reflects variance explained by the full model, including both fixed and random effects (building and participant). Together, these metrics provide the context against which the effects of REGION and CONDITION can be interpreted relative to the total variance in the data.

Where an effect of CONDITION was found, post-hoc comparisons with Tukey correction were conducted to identify which levels of CONDITION drove the effect. Instead of using the raw averages alone, these comparisons were based on estimated marginal means (EMMs) from GLMMs to give a fair comparison, because EMMs are the model’s best estimate of the average outcome for each viewing condition, adjusted for the effects of building characteristics and individual differences. Together, the full analytical framework — model comparisons, variance structure, and post-hoc tests — was applied consistently to both the dwell time and NDC.

### Dwell Time – Local Gaze Pattern

To test the hypothesis that CONDITION, i.e., the simulation of visual field defects, affects local gaze patterns in exploration, we analyzed dwell time as a measure of sustained visual attention towards individual buildings. The results are detailed in Table 1 and depicted in Figure 2A. We first established whether REGION influenced dwell time independently of scotoma condition. Adding REGION significantly improved the model fit (p < .001), indicating that buildings in the inside region attracted longer dwell times than those in the outside region. This pattern was expected, given that the inside region was navigationally accessible. Adding CONDITION to the REGION model further improved the fit (p < .001), whereas adding the REGION x CONDITION interaction did not (p = .55). Taken together, these results suggest that scotoma simulation affected local gaze behavior independently of REGION.

**Figure 2.**
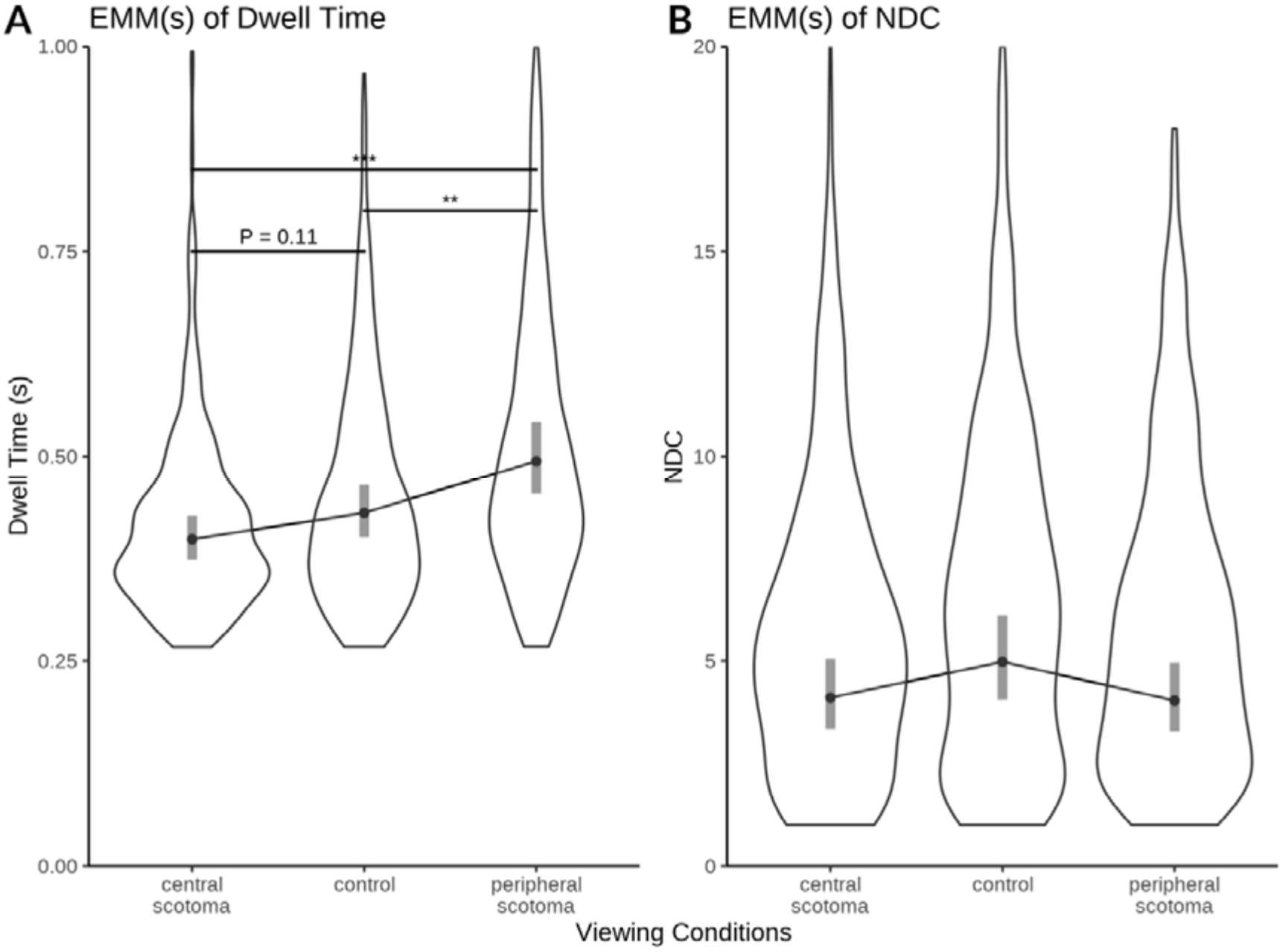
Effect of Simulated Viewing Condition (CONDITION) on Dwell Time and NDC. **(A)** Dwell Time: The violin plot shows the distribution of raw dwell time data. Superimposed are the EMMs (black dots, in seconds) and their 95% CIs (vertical lines) derived from the GLMM. People with peripheral scotoma simulation looked longer than those in the control and the central conditions. **(B)** NDC: Similar to (A), the violin plot shows the distribution of raw NDC. EMMs and their 95% CIs are superimposed. No effect of CONDITION was found.

**Table 1.** Summary of GLMMs for Dwell Time. Models were built in three steps: a null model (only including building and participants), followed by the addition of REGION, and then CONDITION. The REGION × CONDITION interaction model was also tested, but did not improve fit and is therefore not included in the table. Each LRT tests whether adding a factor significantly improved fit over the previous step. ICCs express the proportion of the total variance in dwell time explained by buildings and participants, respectively, in each model. Marginal R² reflects total variance explained by the fixed effects alone; conditional R² reflects the total variance explained by the model including both fixed effects and random effects. Comparing marginal R² across model steps helps quantify the additional explanatory contribution of CONDITION beyond REGION.

| **Models** | **Null Model** | **+ REGION** | **+ REGION<br>+ CONDITION** |
|---|---|---|---|
| LRT | — | *χ*<sup>2</sup>(1) = 13.49<br>*p* < .001\*\*\* | *χ*<sup>2</sup>(2) = 14.99<br>*p* < .001\*\*\* |
| ***Variance Structure*** |  |  |  |
| *ICC*<sub>[*Building*]</sub> (%) | 35.32 | 32.62 | 34.99 |
| *ICC*<sub>[*Participant*]</sub> (%) | 11.94 | 12.72 | 6.24 |
| *R*<sup>2</sup><sub>*GLMM*(*m*)</sub> (%) | — | 11.19 | 23.31 |
| *R*<sup>2</sup><sub>*GLMM*(*c*)</sub> (%) | — | 51.45 | 54.93 |

LRT – Likelihood ratio test
ICC – Intracluster correlation coefficient
GLMM – Generalized Linear Mixed Model
*R*<sup>2</sup><sub>GLMM(*m*)</sub> – Marginal *R*<sup>2</sup> of GLMM
*R*<sup>2</sup><sub>GLMM(*c*)</sub> – Conditional *R*<sup>2</sup> of GLMM

Next, we examined the variance structure underlying these effects in the model with REGION and CONDITION, using the ICCs and R² values reported in Table 1. Building characteristics emerged as the dominant source of variability in dwell time, accounting for approximately a third of the total variance (building-level ICC ≈ 35%). This indicates that some buildings consistently attracted longer dwell times, regardless of who was viewing them or the viewing conditions. Individual differences in gaze behavior, by contrast, played a comparatively minor role (participant-level ICC ≈ 6%). The participant-level ICC was lower than in the REGION-only model. Because CONDITION was manipulated between participants and added to a model with the same building and participant random effects, this pattern is compatible with CONDITION accounting for part of the between-participant variability. More directly, adding CONDITION increased the variance explained by the fixed effects alone, with marginal R² more than doubling compared to the REGION-only model (Table 1). Overall, the full model accounted for approximately half of the total variability in dwell time (conditional R² ≈ 55%), with building-specific characteristics accounting for the largest share, while REGION and CONDITION together explained a substantial portion of the variance.

As a final point for the dwell-time analysis, to identify which scotoma condition(s) drove the overall CONDITION effect, post-hoc comparisons with Tukey corrections were conducted on the EMMs from the model, that included REGION and CONDITION. As depicted in Figure 2A and detailed in Table 3, the peripheral scotoma prolonged dwell times relative to the control condition (EMMs: 0.49s vs. 0.43s, p < .01). In contrast, the central scotoma showed no significant difference to the control condition after correction (EMMs: 0.40s vs. 0.43s, p = .11). Taken together, these results indicate that the peripheral scotoma simulation prolonged the dwell times in exploration, suggesting a specific compensatory strategy for peripheral vision loss while the central scotoma simulation did not produce a significant shift in local gaze behavior.

### Node Degree Centrality – Global Gaze Pattern

To test the hypothesis that CONDITION affects global gaze patterns in exploration, we analyzed NDC as a measure of spatial connectivity within the gaze graph. The results are detailed in Table 2 and depicted in Figure 2B. As for dwell time, we first established the influence of spatial region. Adding REGION substantially improved the model fit (p < .001) even more strongly than observed for dwell time. This indicates that a building’s location within the virtual city strongly determined how many other buildings it was visually connected to. Inside buildings showed higher NDC than outside buildings, consistent with the expectation that spatially central buildings would serve as more frequent connection points in the gaze-graph. Unlike dwell time, adding CONDITION did not significantly improve fit (p = .227), nor did the REGION x CONDITION interaction (p = .12). Taken together, these results suggest that scotoma simulation had no significant effect on global gaze behavior, as reflected in NDC, after accounting for REGION.

**Table 2.** Summary of GLMMs for NDC. Models were built in three steps: a null model (only including building and participants), followed by the addition of REGION, and then CONDITION. The REGION × CONDITION interaction model was also tested, but did not improve fit and is therefore not included in the table. Each LRT tests whether adding a factor significantly improved fit over the previous step. ICC values express the proportion of total variability in NDC explained by buildings and participants, respectively. Marginal R² reflects the total variance explained by the fixed effects alone; conditional R² reflects the proportion explained by the model including both fixed effects and random effects. Comparing marginal R² across model steps helps quantify the additional explanatory contribution of CONDITION beyond REGION.

| **NDC Models** |  |  |  |
| **Models** | **Null Model** | **+ REGION** | **+ REGION<br>+ CONDITION** |
|---|---|---|---|
| LRT | — | *χ*<sup>2</sup>(1) = 66.55<br>*p* < .001\*\*\* | *χ*<sup>2</sup>(2) = 2.96<br>*p* = 0.227 |
| ***Variance Structure*** |  |  |  |
| *ICC*<sub>[*Building*]</sub> (%) | 59.32 | 45.05 | 45.91 |
| *ICC*<sub>[*Participant*]</sub> (%) | 11.63 | 15.63 | 14.02 |
| *R*<sup>2</sup><sub>*GLMM*(*m*)</sub> (%) | — | 27.8 | 28.96 |
| *R*<sup>2</sup><sub>*GLMM*(*c*)</sub> (%) | — | 71.61 | 71.54 |

LRT – Likelihood ratio test
ICC – Intracluster correlation coefficient
GLMM – Generalized Linear Mixed Model
*R*<sup>2</sup><sub>GLMM(*m*)</sub> – Marginal *R*<sup>2</sup> of GLMM
*R*<sup>2</sup><sub>GLMM(*c*)</sub> – Conditional *R*<sup>2</sup> of GLMM

Next, we examined the variance structure underlying these effects in the model with REGION and CONDITION, using the ICCs and R² values reported in **Table 2**. Building-specific properties emerged as the dominant source of variability in NDC, with nearly half of the total variability (building-level ICC ≈ 46%). So, spatially prominent buildings, landmarks, consistently served as hubs in the gaze graph, regardless of participant or CONDITION. Individual differences in exploration behavior, by contrast, played a comparatively minor role (participant-level ICC ≈ 14%). The participant-level ICC changed only slightly compared to the REGION-only model (15.6% to 14.0%). Because CONDITION was manipulated between participants and added to a model with the same building and participant random effects, this pattern is compatible with little between-participant variability in NDC. More directly, adding CONDITION changed the variance explained by the fixed effects only minimally, with marginal R² increasing from 27.8% to 29.0% (Table 2). Overall, the full model accounted for nearly three-quarters of the total variability in NDC (conditional R² = 72%), driven predominantly by REGION rather than by CONDITION.

As a final point in the NDC analysis, to characterize NDC values across viewing conditions despite the absence of a significant CONDITION effect, we examined the EMMs from the model, including REGION and CONDITION. The results are depicted in Figure 2B and detailed in Table 3. As reflected by the overlapping confidence intervals in Figure 2B, NDC values were similar across all viewing conditions (control: 4.98, peripheral scotoma: 4.03, central scotoma: 4.11). Taken together, these results indicate that global gaze behavior during exploration was driven primarily by features of the virtual city itself rather than by CONDITION and was preserved regardless of whether central or peripheral vision was restricted.

**Table 3.**
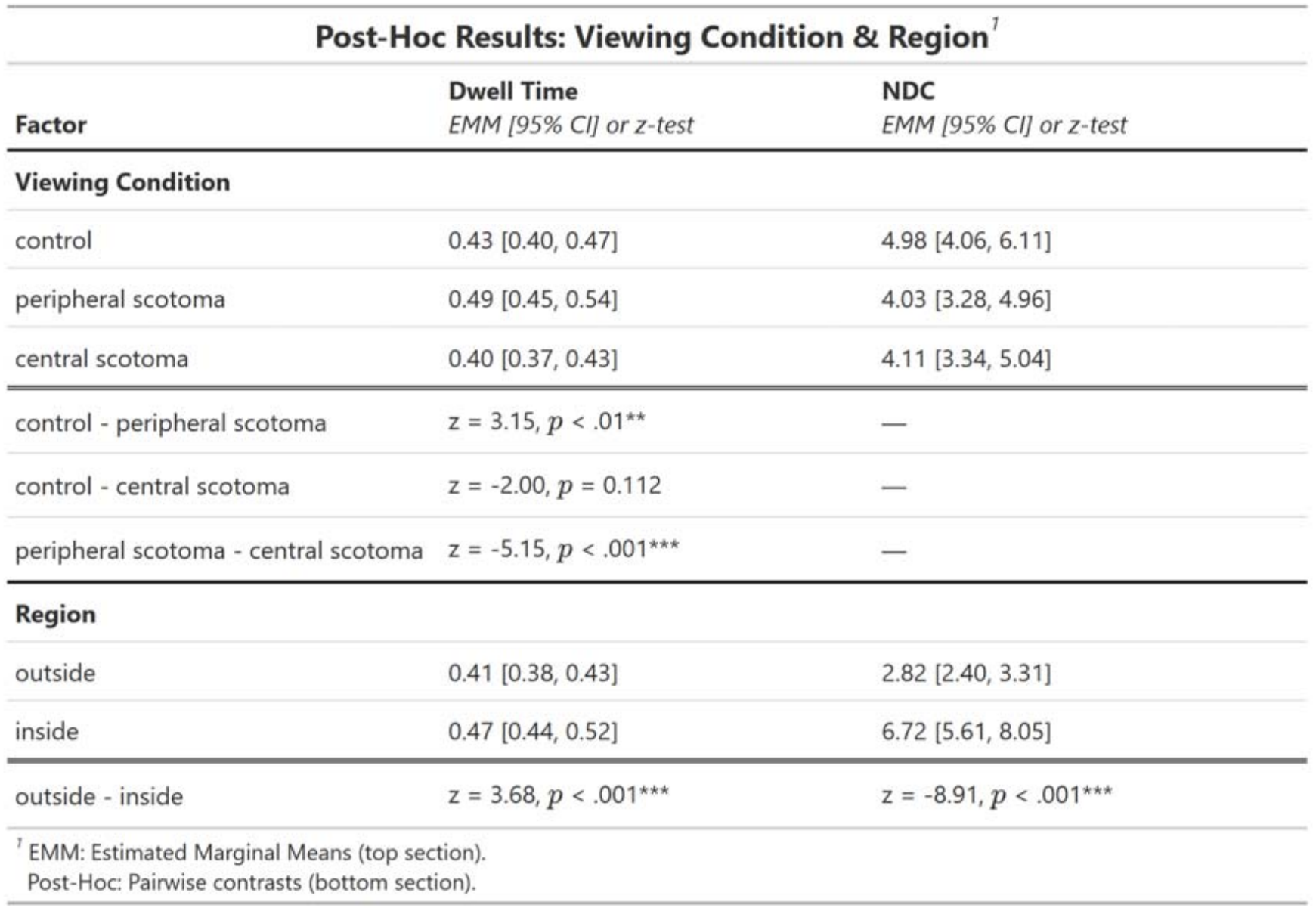
Table for EMMs and Tukey-adjusted post-hoc comparisons. It presents the detailed EMM results in response scale from the model with REGION and CONDITION, and the associated pairwise comparisons. The first part details findings for CONDITION, while the second explains REGION. Note that the NDC post-hoc results for CONDITION are not displayed, as the model comparison was not significant.

| **Factor** | **Dwell Time**<br>*EMM [95% CI] or z-test* | **NDC**<br>*EMM [95% CI] or z-test* |
|---|---|---|
| **Viewing Condition** |  |  |
| control | 0.43 [0.40, 0.47] | 4.98 [4.06, 6.11] |
| peripheral scotoma | 0.49 [0.45, 0.54] | 4.03 [3.28, 4.96] |
| central scotoma | 0.40 [0.37, 0.43] | 4.11 [3.34, 5.04] |
| control - peripheral scotoma | z = 3.15, *p* < .01\*\* | — |
| control - central scotoma | z = -2.00, *p* = 0.112 | — |
| peripheral scotoma - central scotoma | z = -5.15, *p* < .001\*\*\* | — |
| **Region** |  |  |
| outside | 0.41 [0.38, 0.43] | 2.82 [2.40, 3.31] |
| inside | 0.47 [0.44, 0.52] | 6.72 [5.61, 8.05] |
| outside - inside | z = 3.68, *p* < .001\*\*\* | z = -8.91, *p* < .001\*\*\* |

<sup>*1*</sup> EMM: Estimated Marginal Means (top section).
Post-Hoc: Pairwise contrasts (bottom section).

### Pointing Task

At the end of each recording session, the participants performed a pointing task. This was included to prompt participants to focus their attention during the exploration phase in anticipation of this test. In this task, the participants indicated the direction of previously seen target buildings within the inside region of the virtual city. The performance was measured by the absolute angular error between the target and response directions. Across all three viewing conditions, participants performed with a median absolute angular error approximating 90°. Specifically, median angular errors [IQR] were control 76.1° [35.5°-116.5°]; peripheral scotoma 77.7° [36.6°-115.2°]; and central scotoma: 78.8° [32.5°-117.2°]. We expected that 30 minutes of exploration would not suffice to perform above chance in this task, and indeed, the IQRs included the chance level indicated by the mean value of 90° under a uniform response distribution.

## Discussion

Our study reveals a local-global dissociation in gaze control during free exploration under acute simulated-visual field loss. While simulated peripheral scotomas immediately disrupt local target sampling—significantly prolonging building dwell times—the overarching, global structure of spatial exploration remains unaffected by either central or peripheral vision loss. Instead, global landmark selection (measured via NDC) remains dictated by the physical layout of the environment. These findings demonstrate that while short-term sensory restrictions force immediate adaptations in local oculomotor planning, they do not override the robust, layout-guided spatial strategies used to navigate complex real-world environments.

### Visual Scanning: Local Gaze Behavior Under Scotoma Simulation

Previous studies reported that peripheral scotoma simulation increases fixation duration and reduces saccade amplitude during visual search, consistent with a prolonged saccade planning process when peripheral vision is unavailable(Cornelissen et al., 2005). Recently, Veerkamp et al.(Veerkamp et al., 2025) extended these findings to a naturalistic VR search task in a virtual supermarket. Their study confirmed that peripheral scotoma simulation reduced saccade amplitudes, slowed virtual movement speed, and impaired navigation efficiency. The present findings extend this pattern further to a navigational context in which participants primarily had to process the global spatial layout rather than focus on the fine details of individual objects.

A plausible explanation for the longer dwell times under peripheral scotoma simulation is limited peripheral preview of next gaze targets. During normal exploration, peripheral vision allows observers to register nearby buildings and prepare the next gaze shift while maintaining fixation on the current building. Unema et al. describe this wide-field orienting process as an ambient mode of visual processing, whereas the focal mode supports detailed inspection of an individual object(Unema et al., 2005). Similarly, Srikantharajah and Ellard argue that ambient processing depends more strongly on peripheral vision, whereas focal processing depends more strongly on central vision(Srikantharajah & Ellard, 2022). Following these findings, when the peripheral view is restricted, participants can still fixate on a given building, but they have less information to select another and to prepare the next fixation towards it. Hence, this may prolong dwell times. However, this account does not imply that central scotoma simulation shortens dwell times in our setting. The exploration of a city is less about fine-detail inspection, so reduced focal processing would be expected to have limited effects on gaze shift to another building.

This interpretation fits the present task especially well because participants had to orient within a city layout by processing spatial relations and environmental structure, rather than identifying detailed building features. Peripheral degradation, therefore, interfered with the information source most relevant for efficient gaze transitions.

By contrast, a simulated central scotoma did not affect dwell times relative to the control. The nature of the task can help explain the absence of the effect. Because the task depended more on processing the spatial layout than on fine-detail inspection, degrading central vision should have had a limited impact on when participants were ready to shift their gaze. Similarly, Veerkamp et al.(Veerkamp et al., 2025) reported an asymmetry in their VR supermarket search task. Simulated central scotoma left virtual movement speed, exploration duration, and obstacle avoidance unaffected, whereas simulated peripheral scotoma disrupted all three. Their findings suggest that preserved peripheral vision can be sufficient for basic navigation even when central input is degraded. Taken together, the asymmetry between scotoma types is informative, as it indicates that navigation-relevant gaze behavior depends on which region of the visual field is affected and on the visual demands of the task.

### Navigational Strategies: Global Gaze Structure Under Scotoma Simulation

The NDC was not altered by either scotoma type, which suggests that the higher-order structure of visual exploration was preserved under short-term simulation. In the gaze graph, a building with high NDC is one which functions as a visual reference point during exploration, similar to how landmarks function in navigation. Previous work has shown that buildings with high NDC tend to be distinct, located at intersections, and visible from multiple directions — properties that make them a natural landmark candidate(Walter et al., 2022, 2025). The stability of NDC across viewing conditions implies that the identity of these visual reference points was driven by the properties of the virtual city rather than by the viewing condition. Under short-term simulation in healthy participants, these structural features of the virtual city gave rise to a similar global organization of exploration regardless of whether peripheral or central vision was restricted.

The findings on dwell time and NDC support a distinction between two levels of gaze control that respond differently to visual field restrictions. At the local level, gaze behavior is sensitive to visual input and is therefore disrupted when peripheral vision is affected. At the global level, gaze behavior is shaped by the spatial structure of the environment, by navigational goals, and by spatial memory. All of these remain intact when only the quality of visual input is degraded. Overall, it indicates that short-term simulated visual field loss is sufficient to shift local gaze attention but may be insufficient to reorganize which landmarks remain most central for guiding navigation.

### Short-Term Simulation Versus Real Visual Field Loss

The clinical interpretation of the present findings depends on distinguishing between the short-term simulation of impairment in healthy participants and the relatively permanent loss of vision in patients. This distinction maps onto the difference between the immediate effects of defects and the long-term adaptive reorganization that accompanies disease(Ağaoğlu et al., 2022). Participants in the present study experienced acute, brief visual field loss without prior exposure or adaptation. Patients with glaucoma or AMD, by contrast, live with progressive field loss over months to years, during which the oculomotor system reorganizes. In glaucoma, chronic peripheral loss is associated with altered scanning, impaired mobility, and increased risk of falls and collisions(Friedman et al., 2007; Ramulu et al., 2019; Turano et al., 1999). In AMD, patients develop preferred retinal loci that replace the fovea as the functional center of gaze, a compensatory process that emerges over months rather than minutes(Crossland et al., 2005; Verghese et al., 2021). A brief simulation in healthy observers, therefore, may not easily reproduce the full adaptive consequences of visual field pathology. But the simulation of impairment does help to uncover the initial impact of vision loss before compensatory mechanisms emerge which tend to be highly idiosynchratic(Nieboer et al., 2025).

The simulation-pathology gap is widened by two design features. First, the sample consisted of healthy young adults, who likely brought stronger cognitive, motor, and exploratory resources to the task than patient populations(Ramulu et al., 2019). Second, the scotoma was implemented as a Gaussian blur rather than as a genuine retinal pathology. Although blur is more phenomenologically plausible than, e.g., a black mask and better matches patient descriptions of visual loss(Crabb et al., 2013), it still does not recreate the perceptual and adaptive consequences of real scotoma. Consistent with this limitation, Neugebauer et al.(Neugebauer et al., 2024) found that simulated tunnel vision in VR does not fully reproduce patient behavior, and Veerkamp et al.(Veerkamp et al., 2025) likewise argue that patient studies are needed. These constraints do not invalidate the simulation approach, but they do define its scope. The present findings, including ours, are about the immediate sensory consequences of field restriction.

Within these limits, the dissociation between the two metrics still has implications for their potential clinical interpretation. Dwell time showed sensitivity to peripheral field restriction even in healthy observers without oculomotor constraint, whereas NDC remained stable under the same manipulation. This contrast suggests that the two measures may capture different levels of functional impairment, but whether that distinction is clinically useful cannot be determined from short-term simulation alone.

Both measures, dwell time and NDC might serve as candidates for biomarkers. For instance, dwell time changed under brief peripheral scotoma simulation, suggesting sensitivity to the immediate functional consequences of emerging visual field loss before stable compensatory strategies develop. On the other hand, NDC may be informative when genuine pathology and longer-term adaptation reorganize exploration across space(Ağaoğlu et al., 2022; Verghese et al., 2021). In practice, dwell time may be better suited to detect immediate effects, whereas NDC may be more useful for characterizing chronic strategic reorganization.

### Limitations

The between-subjects design with 8 participants per condition means the present study was informative about large effects. That the peripheral dwell time effect emerged despite this constraint suggests it reflects a robust phenomenon. As for NDC, the absence of a significant CONDITION effect should be interpreted cautiously. As formal power analysis for GLMMs requires simulation-based approaches dependent on prior estimates of random effect variance, it is impractical to make retrospective power estimation(Brysbaert & Stevens, 2018).

Pointing task performance was near chance across all groups. Hence, the present study cannot draw strong conclusions about spatial learning. This likely reflects the complexity of the virtual environment relative to the brief exploration period. This limits the scope of inference to exploratory gaze behavior during exploration rather than navigational outcomes. The dissociation between gaze behavior and spatial learning performance is itself noteworthy. It may warrant further investigation with tasks or environments better calibrated to yield measurable learning effects.

### Conclusion and Outlook

VR eye tracking can bridge the gap between clinical visual field testing and the everyday situations in which visual field loss becomes functionally relevant. By combining the controlled simulation of scotomas with gaze-graph analysis, the present study shows that local and global gaze behavior can be separated experimentally during city exploration. This distinction is clinically relevant because patients with glaucoma or AMD may not only lose visual input, but may also develop compensatory gaze strategies during real-world behavior.

Dwell time appears sensitive to the immediate consequences of peripheral visual field loss, whereas NDC may be more informative when chronic pathology and long-term adaptation reshape gaze behavior. Patient studies are therefore the next translational step. Testing these complementary gaze metrics in glaucoma and AMD can clarify whether naturalistic VR paradigms provide functional markers for individualized assessment and monitoring of functional vision impairment beyond what standard perimetry can capture.

## Methods

Data acquisition took place at the Faculty of Behavior and Movement Sciences at the Vrije Universiteit Amsterdam. In compliance with the Declaration of Helsinki, the procedure was approved by the Scientific and Ethics Review Board of the Vrije Universiteit Amsterdam. Written consent was obtained from all participants.

### Participants

A total of 28 participants were included in the study. Inclusion criteria were corrected decimal visual acuity ≥1.0 for each eye, while exclusion criteria were color vision deficiency, epilepsy, and a history of motion sickness. Datasets from 24 participants (aged 18-30 years) entered the analysis, as four had to be excluded due to motion sickness (n = 3) and a glitch in the experiment (n = 1). They were assigned to three groups (n = 8) with different viewing conditions (control, central scotoma simulation, and peripheral scotoma simulation).

### Exploration paradigm

#### Implementation

The experimental setup was implemented using a dedicated VR system consisting of both hardware and software architecture to facilitate tracking and gaze-contingency.

For the display and user interaction, we used the HTC Vive Pro Eye head-mounted display (HMD) (HTC Corporation, Xindian, Taiwan). This HMD provides a 110° diagonal (approximately 107° x 108°) binocular field of view at a 90 Hz refresh rate.

The headset has an integrated eye tracker system from Tobii (Tobii Technology, Stockholm, Sweden). It supports binocular tracking at 120 Hz with a reported accuracy range of 0.5° to 1.1°. This built-in system was used both for implementing the gaze-contingency component of the paradigm and for acquiring gaze data. However, due to plugin limitations within the game engine, the effective sampling rate for data acquisition was limited to 90 Hz.

User input and motion tracking were achieved using two motion-tracked controllers and a Vive Tracker (v2.0) body tracker from the same company. The controllers were used to adjust speed in VR, while the body tracker was used to track the participant’s heading (orientation) and map it onto the virtual avatar.

To run the VR experiment, a computer with an NVIDIA 3060RTX graphics card (NVIDIA Corporation, Santa Clara, CA, USA) and with at least 16GB of RAM was used. This configuration was chosen to consistently maintain 90 frames per second (FPS), which reduces the risk of frame drops and associated side effects in VR(Wang et al., 2023).

The virtual environment was developed and rendered using Unity (Unity v2019.4.11f, Unity Technologies, CA, USA). To interact with the VR hardware (HMD, controllers, and a tracker), SteamVR was used. The eye-tracking data was accessed and utilized in Unity via the SRanipal application. The application provides the necessary real-time gaze input to implement and control the gaze-contingency paradigm during the experiment.

The study environment was a virtual city called Westbrook, designed and developed in Unity, with 244 buildings across 75 virtual hectares. To fit the experiment within the time constraints and scope of the task (30-minute exploration), a boundary restriction was introduced around the center of the city by placing some accidents, i.e., trees on the road and police cars blocking a road. The design led to two distinct areas: an inside area with 50 buildings, and an outside area with 194 buildings (**Figure 3**), which was measured and accounted for as a potential confounding factor in the analysis.

**Figure 3.**
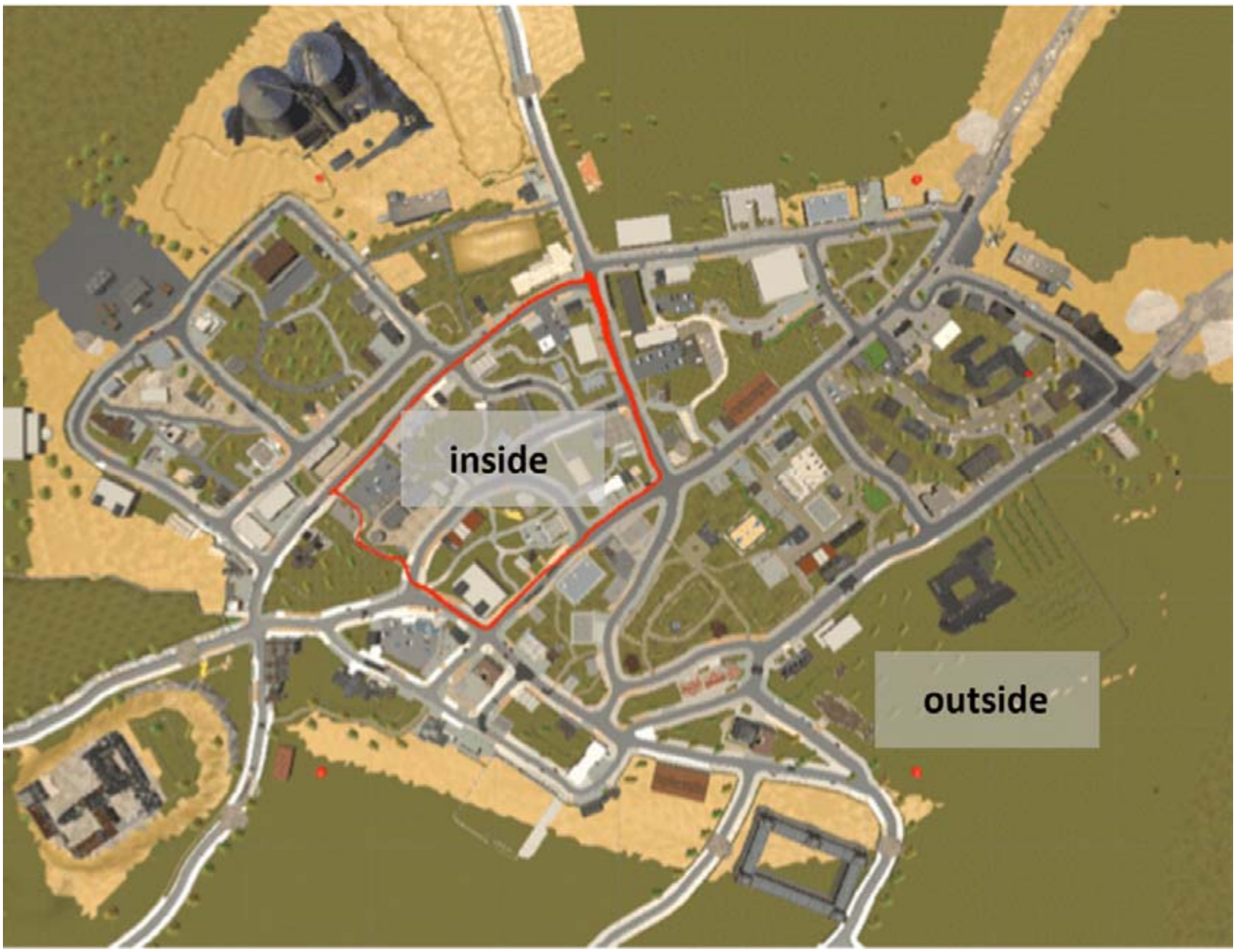
Overhead view of the virtual city environment, Westbrook. The city contains 244 buildings. The red boundary line around the center divides the two areas: The inside area contains 50 buildings while the outside one has 194 buildings. The area was included in the analysis as a confound.

We applied three different viewing conditions to investigate the effect of scotoma types on exploration (Figure 1A): One condition without scotoma, termed the “Control” condition, that contained normal viewing conditions with the full visual field, matching the HMD’s native binocular field of view; and two conditions with simulated scotoma, (i) a “Central” simulated scotoma, where the scotoma simulation affected the 5° radius around fixation, and (ii) a “Peripheral” simulated scotoma, where the scotoma simulation affected outside the central 5° radius around fixation(Loschky et al., 2019).

The simulated scotomas were generated by means of a Kawase Blur filter(Strugar, 2014), which provides soft-edged visual defocus similar to a Gaussian filter. Thus, the manipulation simulated regional degradation rather than an absolute scotoma(Ryu et al., 2015). As this was a gaze-contingent paradigm, the filters were dynamically rendered according to the participant’s gaze. The average system latency between gaze measurement and filter repositioning was not measured but perceptually undetectable, ensuring the scotoma sufficiently followed gaze shifts.

#### Procedure

A general preparation of the participant was followed by three phases of the experiment: (i) Familiarization phase, (ii) “exploration phase” for gaze data collection, and (iii) “pointing task phase” to ensure attention during the preceding exploration phase. Detailed instructions were provided before each phase.

#### Preparation

At the beginning of the familiarization, participants were briefed that they would undergo three phases: a familiarization phase, an exploration phase, and a pointing task phase. Subsequently, they were familiarized with the experimental equipment, including the head-mounted display (HMD) and controllers, with button use for movement in VR to ensure proper use and fit. Controller buttons for movement in VR were explained. The body tracker was clipped to a belt positioned along the spine at the L3–L5 level, approximately centered at the level of the waistline, to minimize motion artifacts independent of whole-body movement. The HMD was aligned to each participant’s eyes to ensure clear binocular vision. Participants were seated on a swivel chair.

#### Familiarization phase

The purpose of this phase was to familiarize participants with the movement procedure during the exploration phase; therefore, no scotoma simulation was applied.

Participants were instructed to reach a target object (a statue) in a small virtual environment, but they were separated from the target, which was visible behind a glass wall. So, the wall blocked the direct path to the target. Hence, to reach the target, a specific bypass route had to be traveled by performing a combination of body rotations while seated on the swivel chair. Once the participants reached the target, they practiced taking a photo with the controller in their right hand to familiarize themselves with the interaction mechanics. After about 5 minutes of this session, participants were typically accustomed to the VR movement controls.

#### Exploration phase

The exploration phase was the epoch of the experiment during which the actual data of the present study were acquired, i.e., the eye-tracking data during the exploration of Westbrook. Prior to starting this phase, the participants were briefed about their task and the environment. They learned that they would visit a virtual city, Westbrook, where a street art event had taken place. They were instructed to explore the city freely for 30 minutes, “as tourists” taking photos of any objects or locations of interest. This framing emphasized exploratory behavior rather than targeted search.

Subsequently, the eye tracker was calibrated by adjusting the interpupillary distance and using the standard calibration procedure from SRanipal. After successful validation of the calibration, the exploration began. During the exploration, the eye tracker recorded participants’ gaze direction, with buildings labeled as regions of interest.

To reduce cybersickness, participants took a 5-minute break after every 10 minutes of exploration. Additional breaks within each 10-minute block were permitted upon request, but the scheduled 5-minute break was always maintained. During any break, the simulation and data recording were paused. Because the headset was removed during these intervals, the eye tracker was recalibrated each time before resuming exploration. This ensured that 30 minutes of reliable exploration data were acquired for each participant.

#### Pointing task

Finally, participants completed a spatial pointing task in Westbrook under the same viewing conditions as in the exploration phase. In the beginning, they learned that they would point to buildings from predefined locations in the inside region. If they were unsure of the location of a target building, they were advised to follow their intuition to obtain a response.

After a brief tutorial on the task, an image of a target building from the inside region of the city was presented, and the participants were required to indicate, via double trigger on the controller, the direction of the building’s location relative to their current position. After four trials, participants were teleported to a new position in the environment. The task included 24 trials in total. Pointing performance was quantified as the absolute angular error between the target direction and the response direction.

#### Preprocessing

To extract the relevant information from the eye tracking data for this study, several preprocessing steps were applied using the pipeline defined and detailed in studies by Walter et al(Walter et al., 2022, 2025). These steps addressed three main points to ensure reliable analysis:

1. The proportion of data labeled as missing from each participant was checked against a 30% threshold. The data of all participants met this criterion (< 9%), so no one was excluded.
2. An interpolation algorithm was applied to combine fragmented observations, collected at 90 Hz, into coherent events. Through this process, short gaps of missing data (< 266.66 ms) occurring between samples labeled with the same building were filled in and relabeled with the label of the building. So, we treated the brief missing data as continuous observation of the same building.
3. After interpolation, a threshold-based gaze event classification was applied to remove events shorter than 266.66 ms and thereby retain only sustained building observations. This resulted in substantial data reduction, retaining between 14.2% and 24.2% of events per participant, yielding a total of 17,926 gaze events.

Following these preprocessing steps, we performed an additional aggregation step for our analysis. To account for repeated observations within participant-building combinations, we computed the median gaze duration for each unique building-participant pair. This resulted in 1,829 gazes (unique building-participant pairs) for the main analysis.

### Outcome Measures

The main analysis focused on two distinct measures extracted from the eye-tracking data of the exploration phase, using the preprocessing pipeline, that represented local and global aspects of participant behavior.

i. Dwell Time: This local measure of sustained visual attention is operationally defined as the duration of an event where a participant continuously gazed upon a specific building without a gaze transition to another building. Thus, one dwell-time event could include one or more consecutive fixations on the same building, provided that gaze was not interrupted by a transition to a different building.
ii. Node degree centrality (NDC): This general measure of global exploration behavior is a network analysis metric derived from a gaze-graph analysis introduced by Walter et al.(Walter et al., 2022). In graph theory, NDC is defined as the sum of unique edges connected to a specific node. In our current setting of a gaze graph, the NDC for a building is calculated as the total number of unique buildings to which a participant’s gaze transitioned immediately before or immediately after gazing at the given building. This yielded one NDC value per building for each participant and condition, which was then entered into the statistical analysis as the global exploration outcome. It measures a building’s visual importance during exploration behavior.

### Analysis and Statistics

We performed the analysis in R(Team, 2025) (v4.5.0) using lme4(Bates et al., 2015) (v1.1) for mixed models, emmeans(Lenth, 2025) (v1.11) for estimating marginal means from models. We conducted separate analyses for dwell time and NDC using hierarchical generalized linear mixed models (GLMMs).

In those models, both measures were structured at the level of individual building-participant pairs: Dwell time was represented as the median viewing duration per pair, while NDC was entered as the observed edge count per building-participant pair. This observation-level structure allowed the GLMM to estimate the effects of both factors across all buildings and participants without collapsing either. We therefore included buildings and participants as random effects to account for building-specific characteristics and individual differences.

As for the link function of those models, dwell time was modeled using a gamma distribution with an inverse link function to account for the characteristic right-skewness and strictly positive nature of continuous temporal data. For NDC, we employed a Poisson distribution with a log link function, appropriate for discrete count data over a fixed interval, as confirmed by a dispersion test (dispersion = .79, p = .41).

We applied a nested model comparison strategy using the likelihood ratio test (LRT), determining the significance of the fixed factors: (0) model with only intercept, (1) model including region [REGION: inside-outside] as a fixed effect to test the effect of REGION as a confound, and (2) a model adding simulated viewing condition [CONDITION: control-peripheral scotoma-central scotoma] as a fixed effect over model 1 to test the effect of CONDITION as a main hypothesis of the study. (3) The model, including the interaction term (REGION x CONDITION), was also included to check whether there was an effect of REGION on CONDITION. The results of these model comparisons are presented on the model scale (see **Table 1** and **Table 2**).

Following the model comparisons, we used EMMs derived from model 2 to test differences between the levels of REGION and CONDITION. Pairwise comparisons were performed, and we adjusted for multiple comparisons using the Tukey method. All reported effects and means are presented as EMMs on the response scale in the text.

## Data Availability

The code for processing the data is publicly available on <u>GitHub,</u> but the data are available upon request. Please contact the corresponding author for data availability.

## Acknowledgements

The study has received funding from the European Union’s Horizon 2020 research and innovation programme under the Marie Sklodowska-Curie grant agreement (No. 955590) and from German Research Foundation (DFG; #658883; HO-2002/20-1).

We appreciate the help of Kirsten Veerkamp from the Department of Human Movement Sciences in Vrije Universiteit Amsterdam for the development of the scotoma simulation in Unity and the recruitment system at the university.

## Author Contributions

Conceptualization: SA, JLW, PH, MBH.

Methodology: SA, JLW, PH, MBH.

Investigation: SA, PK, MBH.

Data curation: SA.

Formal analysis: SA, KOA, PK, MBH.

Writing – original draft: SA, MBH.

Writing – review & editing: SA, JLW, DLM, KOA, PK, MBH.

All authors read and approved the final manuscript.

## Additional Information

The authors declare no competing interests.

## Notes

https://github.com/SanD94/gaze-graphs-in-spatial-navigation

### Competing Interest Statement

The authors have declared no competing interest.

