## Supplementary Figure S1 and Tables S1 and S2 for "Effects of a Simulated Scotoma on Gaze Behavior during the Exploration of a Virtual City"

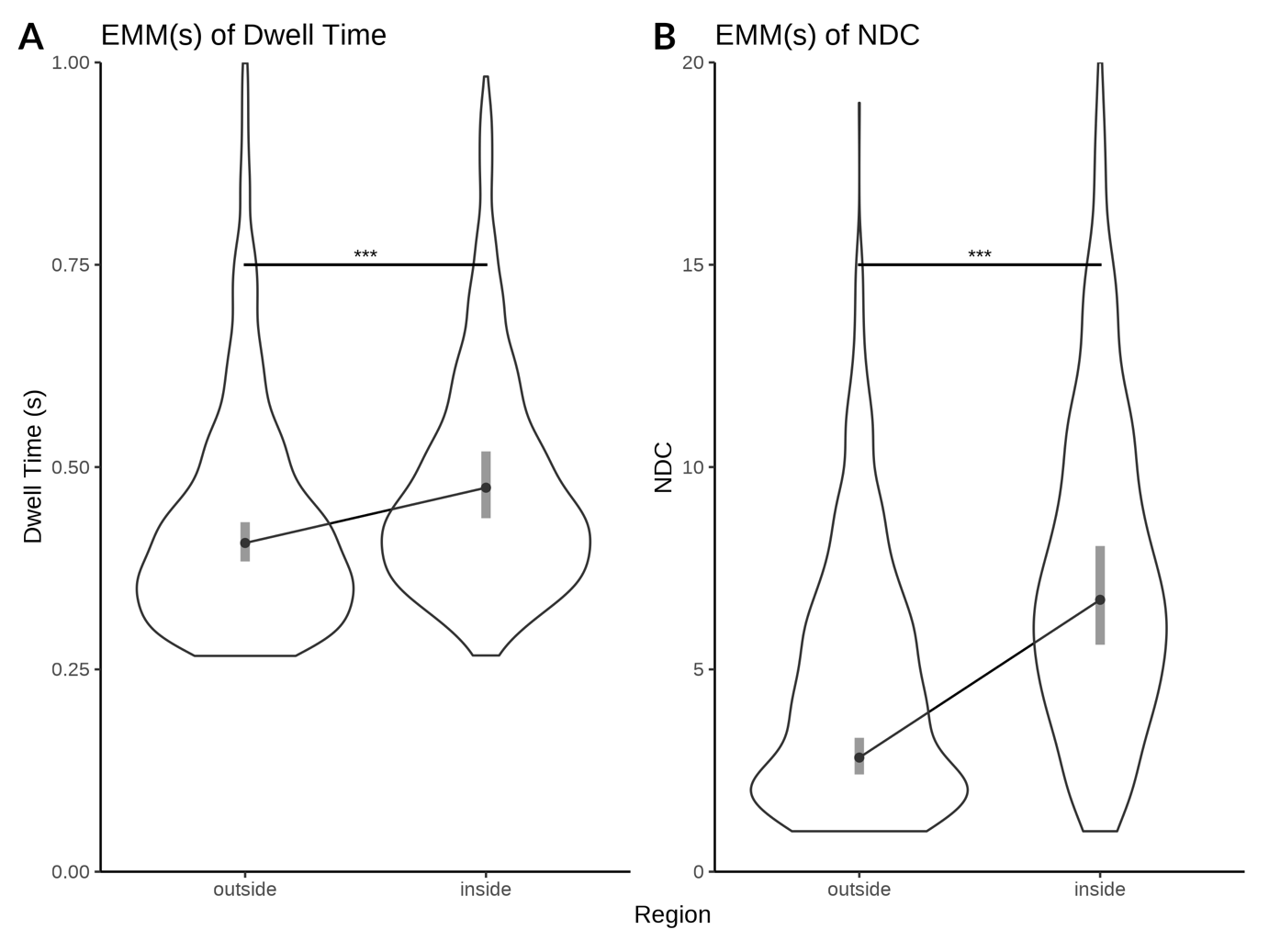

**Figure S1. Effect of Region (REGION) on Dwell Time and NDC.** The violin plot showing the distribution of the raw data across REGION. Superimposed are EMMs (black dots) and their corresponding 95% CIs (vertical lines) derived from the full models. **(A)** Dwell Time: It was significantly longer in the “inside” REGION (p < 0.001). **(B)** NDC: It was higher in the inside REGION (p < 0.001).

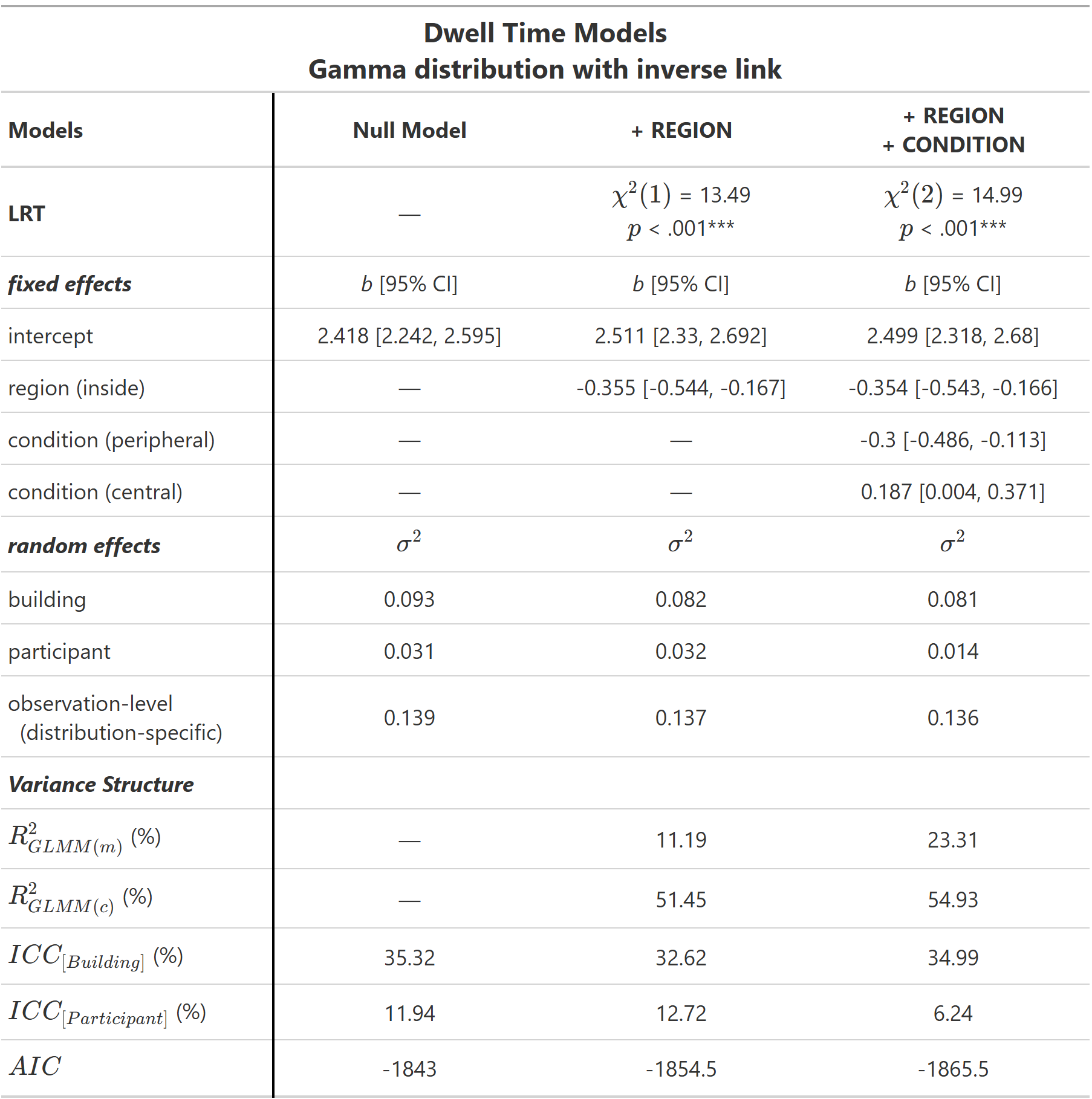

**Table S1** **Summary of GLMMs for Dwell Time.** The table presents results for the three nested models of Dwell Time: the null model (intercept only) results for the three nested models of Dwell Time: the null model (intercept only), the model with REGION, and the model with REGION and CONDITION. Hierarchical model comparisons were conducted using LRT, reporting the χ² statistic and the associated p-value. The fixed effects are reported on the model scale. Model fit and variance partitioning are shown via the marginal (GLMM_m_) and conditional (GLMM_c_) variance, as well as the intra-class-correlation (ICC) for both building and participant random effects. Lower Akaike Information Criterion (AIC) values indicate better model fit.

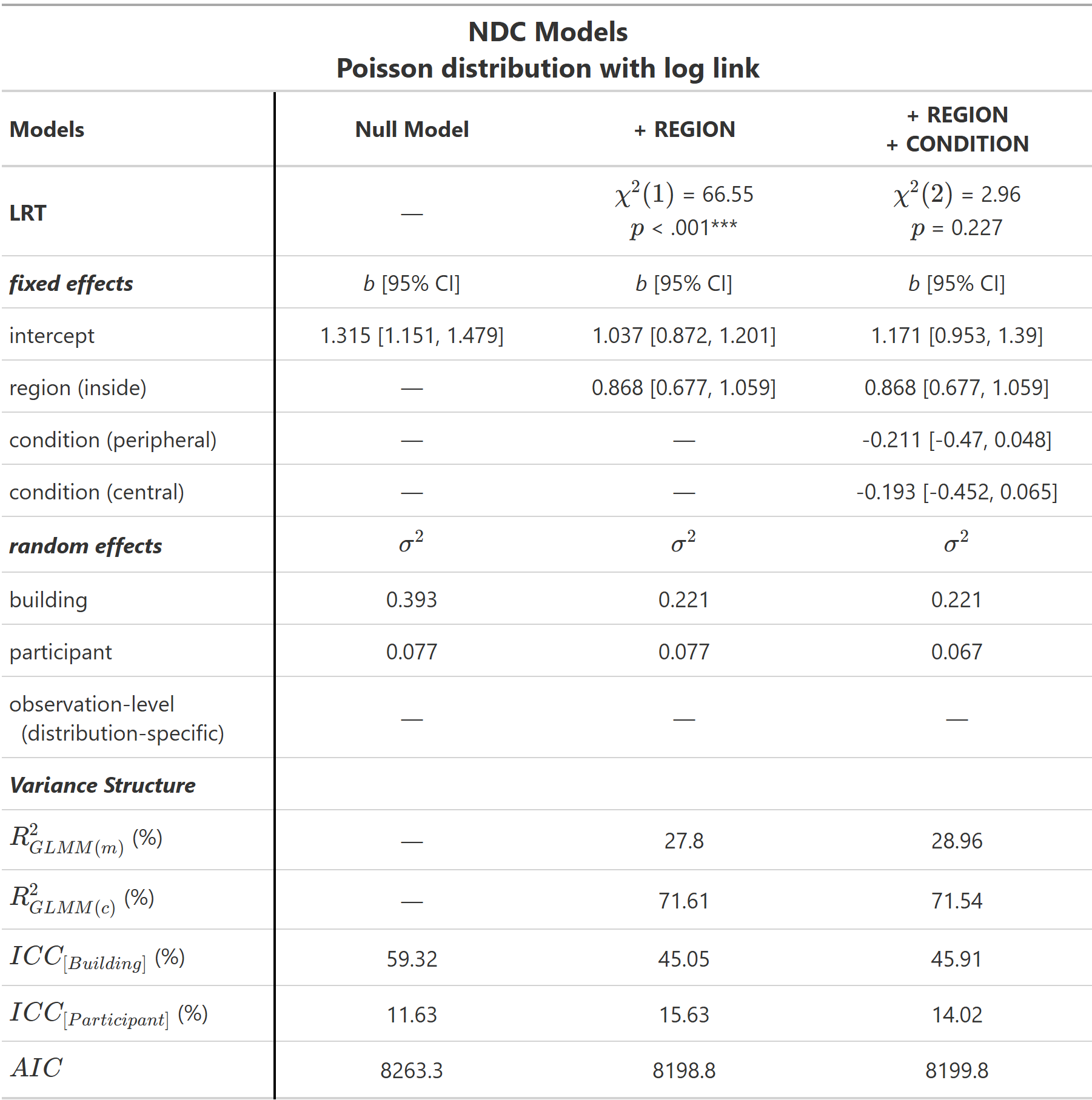

**Table S2 Summary of GLMMs for NDC.** The table presents results for the three nested models: the null model (only intercept), the model with REGION, and the model with REGION and CONDITION for NDC. Hierarchical model comparisons were conducted using LRT, reporting the χ² statistic and the p-value. The fixed effects are reported on the model scale. Model fit and variance partitioning are shown using the marginal (GLMM_m_) and conditional (GLMM_c_) variances, as well as the intra-class correlation (ICC) for both building and participant random effects. Lower Akaike Information Criterion (AIC) values indicate better model fit.
